# CreatiPhage-1.6: Scaling an autoregressive DNA language model for bacteriophages

**DOI:** 10.64898/2026.11.30.769980

**Authors:** Hao Ding, Nannan Wu, Tianyi Qiu

## Abstract

We present CreatiPhage-1.6, a 299.06M-parameter autoregressive DNA language model for bacteriophages pretrained exclusively on 918,726 viral records spanning 39.90 billion bases. Building on the stabilized training recipe of CreatiPhage-1.5, CreatiPhage-1.6 scales the backbone to 16 layers and hidden width 1,024 over 43,562 steps while keeping the layer-wise near-zero feed-forward momentum fraction at most 2.12 *×* 10^*−*7^. On 7,500 held-out phage genomes, CreatiPhage-1.6 lowers test perplexity to 2.7939, outperforming CreatiPhage-1.5 (2.9753), CreatiPhage-1 (3.3550), megaDNA (3.5491), and Evo 1 7B (2.9628). Using 4% of the parameters of 7B generalist models, it comes within 1.9% of Evo 2 7B (2.7412) and maintains lower per-base cross-entropy than earlier CreatiPhage models across 65.5 kb, well beyond its 4,096-token local attention window. Although pretrained without bacterial host genomes, CreatiPhage-1.6 improves over CreatiPhage-1.5 on *E. coli infA* fitness (*ρ* = 0.7873) and on the Ryu (*ρ* = 0.6349) and DH10B (*ρ* = 0.6758) translation-efficiency assays, exceeds Evo 2 7B on three of four bacterial translation benchmarks, and reaches 0.9960 AUROC on three-domain classification. Across 1,024 *de novo* sequences with zero whole-record matches to all 918,726 training genomes, CreatiPhage-1.6 lifts median ESMFold marker pLDDT from 36.06 to 52.12, raises Phold functional coverage from 7.18% to 10.81%, recovers 109 High-quality CheckV records, expands compact canonical packaging modules (*≤* 20 kb) from 72 to 103, and increases five-module whole-genome co-occurrence from 10 to 37 records. Among high-confidence folds at pLDDT *≥* 70, 56.5% share *<* 50% sequence identity with any training protein. Finally, on 28 held-out test phages, top-likelihood zero-shot capsid completion from 5.7–31.9 kb natural operon prefixes (four samples per target) recovers predicted wild-type capsid folds at a median TM-score of 0.8304 (mean pLDDT 78.84; 22 of 28 targets at TM *≥* 0.75). Completed capsids diverge to a median 39.1% wild-type and 56.8% maximum training-pool sequence identity, including twilight-zone completions below 30% wild-type and 40% training identity that preserve the native capsid fold.

## Introduction

Autoregressive DNA language models learn genomic syntax directly from nucleotide sequences, supporting likelihood scoring, representation transfer, and *de novo* genome generation across compact viral testbeds [1]. Earlier phage-specialized models operated near 140M–145M parameters: megaDNA [1] and the 144.50M-parameter CreatiPhage-1 (released as CreatiPhage-145M [2] and used to initialize CPDD [3]) were trained on gut-enriched viral sequences drawn from a 99,429-record source collection (4.77 Gbp; 94,469 training and 4,960 validation records in CreatiPhage-1). CreatiPhage-1.5 (140.27M parameters) [4] subsequently expanded pretraining to 787,316 viral records (33.06 Gbp) while stabilizing optimization through delayed feed-forward weight decay, a narrower final SwiGLU projection, and a 64-way auxiliary triplet readout. In parallel, 7B-parameter generalist models have scaled pretraining across multiple domains, spanning hundreds of billions of prokaryotic and phage nucleotides in Evo 1 [5] and trillions of nucleotides across bacteria, archaea, eukaryotes, and phages in Evo 2 [6]. Whether scaling a compact, phage-exclusive backbone alongside a broader high-quality viral corpus can approach 7B generalists and support chromosome-scale operon completion remains unclear.

Here we introduce CreatiPhage-1.6 (299.06M parameters), pretrained solely on 918,726 dereplicated viral records (39.90 Gbp) without bacterial host genomes. We benchmark CreatiPhage-1.6 against five phage-specialized and 7B generalist models on shared held-out genomes and six frozen-representation tasks, then audit 1,024 unconditionally generated sequences for viral quality, completeness, multi-operon synteny, protein foldability, and sequence novelty against all 46.87M training proteins. Finally, we profile context integration across 65.5 kb and demonstrate zero-shot capsid gene completion from natural operon prefixes on held-out phages.

## 2 Results

### 2.1 A 300M-parameter backbone and an expanded 39.90 Gbp viral corpus

The 299.06M-parameter CreatiPhage-1.6 scales the single-nucleotide CreatiPhage architecture to 16 Transformer layers and hidden dimension 1,024 (Fig. 1a–d). Every fourth layer (layers 1, 5, 9, and 13) applies global causal attention, whereas the remaining 12 layers use 4,096-token sliding-window causal attention. Layer 2 integrates Engram sequence-indexed memory (262,144 slots, dimension 384), and learned block attention residuals operate with block size 4 across the stack. Bias-free SwiGLU feed-forward layers use intermediate width 4,608 in layers 1–15 and narrow to 2,304 in layer 16. As in CreatiPhage-1.5, the final normalized hidden state feeds a tied seven-token primary readout (`BOS/PAD`, `A`, `T`, `C`, `G`, `EOS`, and `FRAGMENT`) alongside a 64-way auxiliary triplet readout during training (Fig. 1b,e).

**Figure 1:**
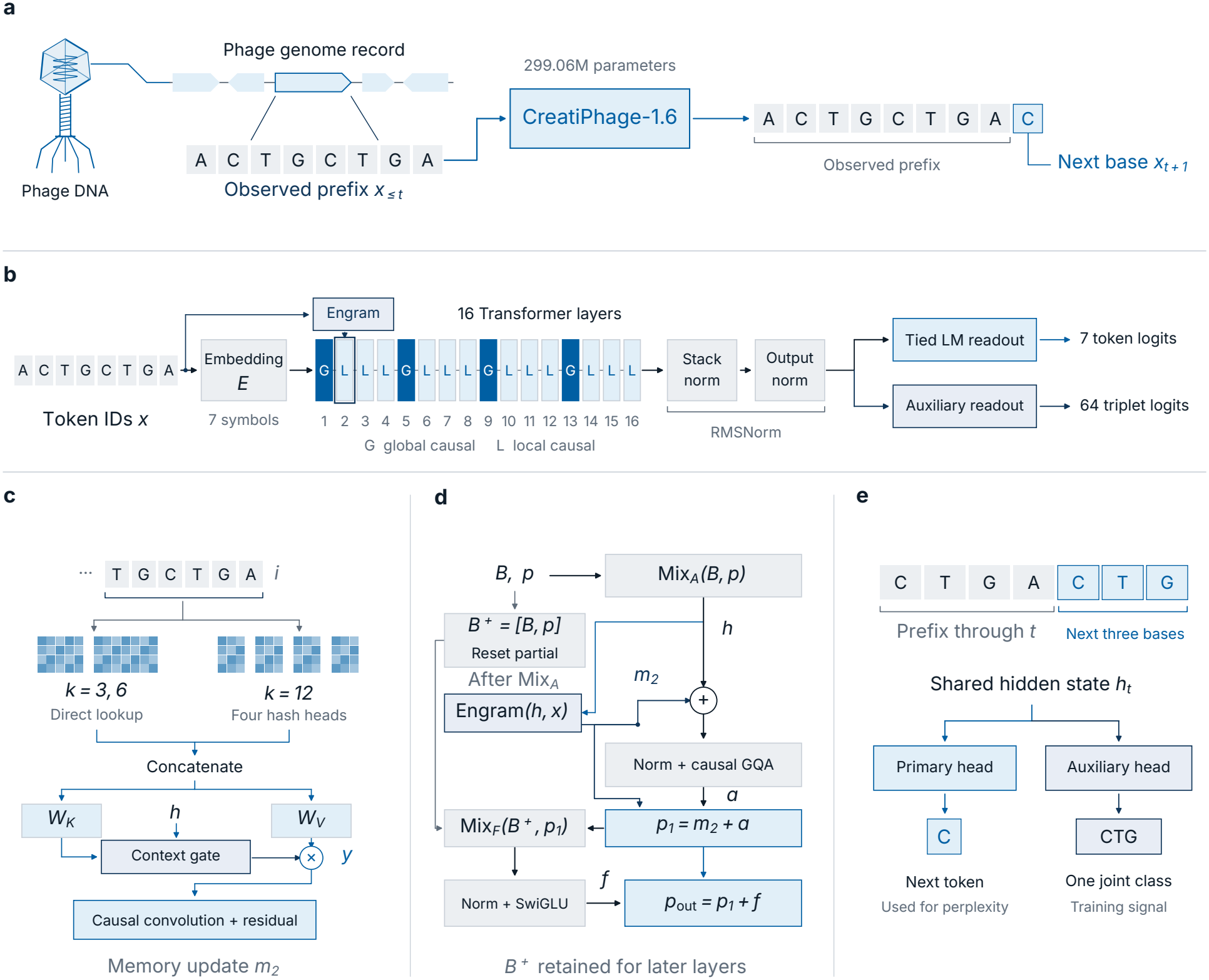
The CreatiPhage-1.6 autoregressive architecture. **a**, The 299.06M-parameter model reads the observed prefix (gray) and predicts the next base (blue). The sequence is illustrative. **b**, The 16-layer stack combines local sliding-window and periodic global causal attention (layers 1, 5, 9, and 13). The primary readout shares weights with the seven-token input embedding. **c**, Layer-2 Engram memory retrieves a representation of trailing *k*-mers (*k ∈ {*3, 6, 12 }) and gates it with the hidden state. **d**, Block attention residuals mix completed block states (*B*) and the partial state (*p*) before attention and feed-forward sublayers. The diagram shows layer 2 with Engram update *m*_2_. GQA denotes grouped-query attention. **e**, The primary head predicts the next token and supplies all reported perplexities, while the auxiliary head predicts the next three bases jointly during training. Layout and phage artwork follow the CreatiPhage-1.5 and CPDD schematics [4, 3].

In parallel, we expanded the high-quality viral training core by applying CheckV quality grading to previously ungraded upstream viral records, promoting 131,410 additional Complete and High-quality representatives (6.832 Gbp) into the CreatiPhage-1.5 core. The resulting corpus comprises 546,311 Complete or High-quality core records (26.784 Gbp) and 372,415 Medium-quality fill records (13.111 Gbp), totaling 918,726 viral records and 39.90 Gbp with no bacterial genomes (Section 3.1). The frozen validation (3,000 records) and test (7,500 records) splits remain identical to CreatiPhage-1.5, enabling direct perplexity comparisons across all six models. Across two core passes (forward and reverse complement) supplemented by non-repeated medium-tier fill, planned training exposure spans 66.68 billion non-padding tokens over 43,562 optimizer steps. Throughout all 87 diagnostic checkpoints (steps 500 to 43,500), the CreatiPhage-1.5 stabilization recipe kept the layer-wise maximum fraction of near-zero Muon momentum entries (| *m* | *<* 10^*−*30^) at most 2.12 *×* 10^*−*7^ (0.00% to two decimal places) across all 16 SwiGLU layers, with only 1.26% of units falling below 1% of their layer’s 90th-percentile weight norm at step 43,500. At matched step 21,000, validation cross-entropy dropped from 1.1508 nats/token under the unstabilized 145M recipe and 1.1394 nats/token in CreatiPhage-1.5 to 1.1182 nats/token in CreatiPhage-1.6, before reaching 1.0279 nats/token at step 43,000.

### 2.2 Perplexity and representation transfer against phage and 7B generalist models

On the shared 7,500-genome held-out test split, CreatiPhage-1.6 lowered perplexity to 2.7939, improving by 6.1% over CreatiPhage-1.5 (2.9753), 16.7% over CreatiPhage-1 (3.3550), and 21.3% over megaDNA (3.5491; Table 1; Fig. 2a). Against the 7B-parameter Evo baselines, CreatiPhage-1.6 outperformed Evo 1 7B (2.9628) by 5.7% and came within 1.9% of Evo 2 7B (2.7412) despite using roughly 23-fold fewer parameters. Rankings on the 3,000-genome validation split were identical.

**Table 1:**
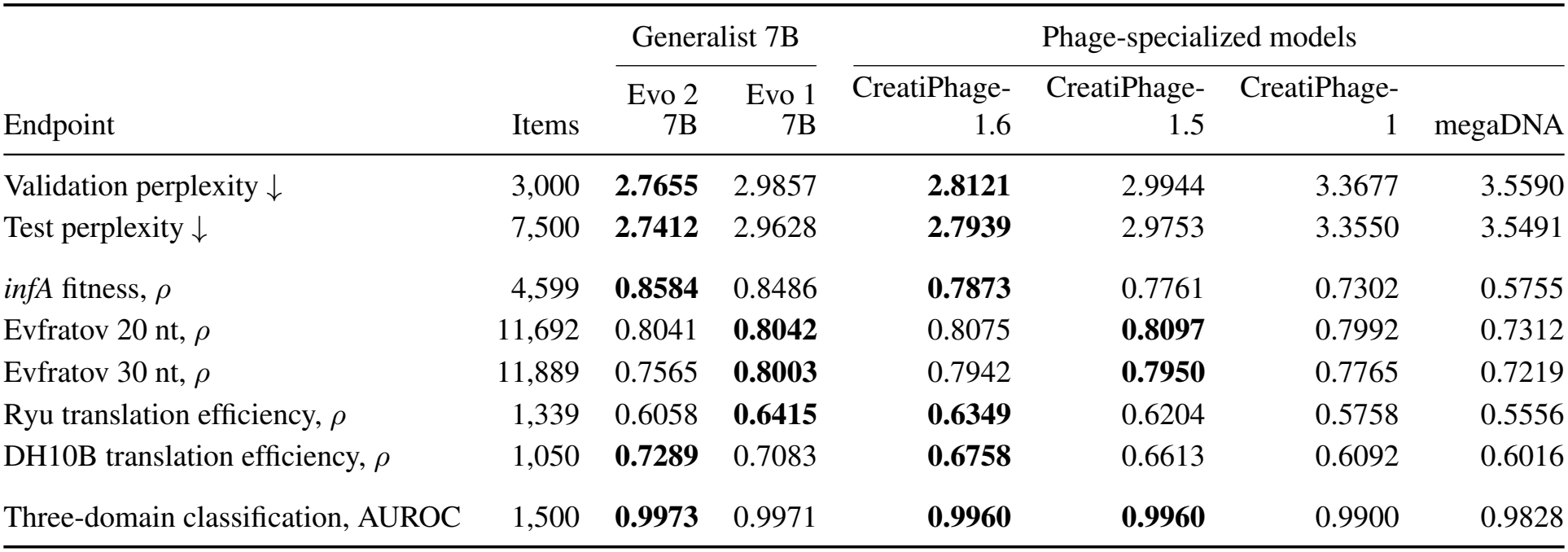
Predictive benchmarks across phage-specialized and 7B-parameter DNA language models. All models use identical held-out genome splits and frozen-representation task definitions. CreatiPhage models saw only bacteriophage genomes during pretraining, whereas Evo 1 7B and Evo 2 7B trained on multi-domain corpora containing bacterial genomes. Bold denotes the best value within each model group (Generalist 7B and Phage-specialized).

|  |  | Generalist 7B |  | Phage-specialized models |  |  |  |
| Endpoint | Items | Evo 2 7B | Evo 1 7B | CreatiPhage-1.6 | CreatiPhage-1.5 | CreatiPhage-1 | megaDNA |
|---|---|---|---|---|---|---|---|
| Validation perplexity ↓ | 3,000 | **2.7655** | 2.9857 | **2.8121** | 2.9944 | 3.3677 | 3.5590 |
| Test perplexity ↓ | 7,500 | **2.7412** | 2.9628 | **2.7939** | 2.9753 | 3.3550 | 3.5491 |
| *infA* fitness, *ρ* | 4,599 | **0.8584** | 0.8486 | **0.7873** | 0.7761 | 0.7302 | 0.5755 |
| Evfratov 20 nt, *ρ* | 11,692 | 0.8041 | **0.8042** | 0.8075 | **0.8097** | 0.7992 | 0.7312 |
| Evfratov 30 nt, *ρ* | 11,889 | 0.7565 | **0.8003** | 0.7942 | **0.7950** | 0.7765 | 0.7219 |
| Ryu translation efficiency, *ρ* | 1,339 | 0.6058 | **0.6415** | **0.6349** | 0.6204 | 0.5758 | 0.5556 |
| DH10B translation efficiency, *ρ* | 1,050 | **0.7289** | 0.7083 | **0.6758** | 0.6613 | 0.6092 | 0.6016 |
| Three-domain classification, AUROC | 1,500 | **0.9973** | 0.9971 | **0.9960** | **0.9960** | 0.9900 | 0.9828 |

**Figure 2:**
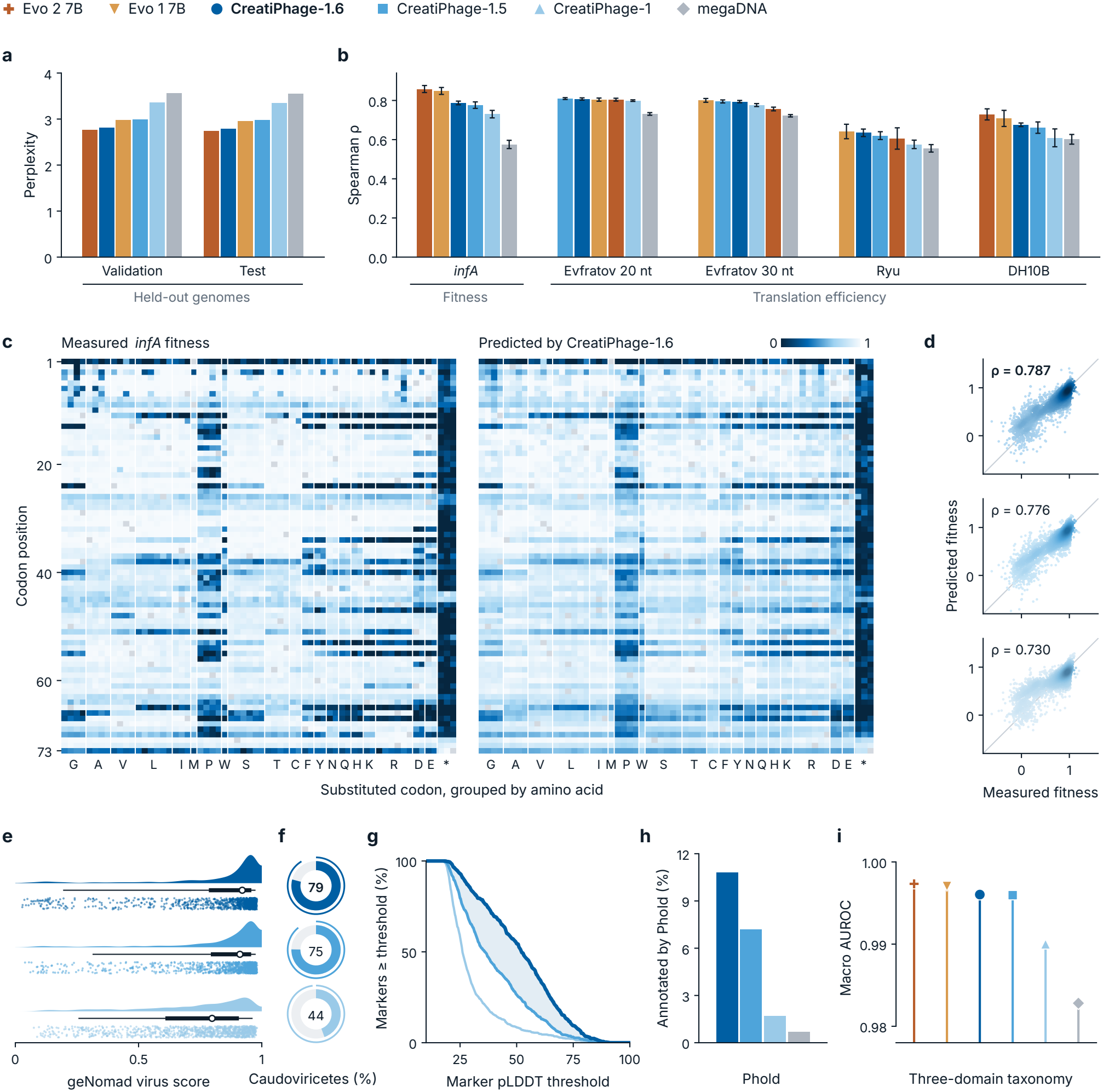
Predictive benchmarks and generated-genome evaluation. **a**, Validation and test perplexity across all six models on shared held-out phage splits, ordered low to high. **b**, Mean five-fold Spearman correlation on *infA* fitness and four bacterial translation-efficiency assays across all six models, ordered high to low within each assay. Whiskers show one standard deviation across five folds for every model. CreatiPhage models saw no bacterial genomes during pretraining. **c**, Measured *infA* fitness and out-of-fold predictions from CreatiPhage-1.6, by codon position and substitution. **d**, Out-of-fold predicted versus measured *infA* fitness for CreatiPhage-1.6 (top), CreatiPhage-1.5 (middle), and CreatiPhage-1 (bottom). **e**, geNomad virus scores across all 1,024 generated sequences for CreatiPhage-1.6, CreatiPhage-1.5, and CreatiPhage-1. Thick bars mark the interquartile range, thin lines span the 5th–95th percentiles, and open circles mark the median. **f**, Share of generated sequences assigned to *Caudoviricetes* for the three CreatiPhage models; outer arcs mark the corresponding training-corpus baseline (Section 3.4). **g**, Fraction of 600 ESMFold-folded marker proteins reaching each pLDDT threshold for the three CreatiPhage models. The shaded region highlights the gain from CreatiPhage-1.5 to CreatiPhage-1.6. **h**, Share of predicted proteins assigned a Phold functional category across the four phage generative models. **i**, Macro AUROC on three-domain classification (1,500 fragments) across all six models, ordered high to low.

All five functional regression benchmarks measure bacterial gene fitness or translation efficiency in *Escherichia coli*. Because CreatiPhage models never observed bacterial host genomes during pretraining, their predictions transfer purely from phage coding and regulatory grammar, whereas Evo 1 7B and Evo 2 7B pretrained directly on extensive bacterial sequence. Even in this zero-host regime, CreatiPhage-1.6 raised *infA* fitness correlation over CreatiPhage-1.5 from 0.7761 to 0.7873 while halving fold standard deviation from 0.0166 to 0.0093 (Fig. 2c,d). Spearman correlation also improved on Ryu (0.6204 to 0.6349) and DH10B (0.6613 to 0.6758), and remained comparable on Evfratov 20 nt (0.8075 versus 0.8097) and Evfratov 30 nt (0.7942 versus 0.7950; Fig. 2b).

Against the 7B generalist baselines, CreatiPhage-1.6 exceeded Evo 2 7B on three of the four bacterial translation-efficiency assays—Evfratov 20 nt (0.8075 versus 0.8041), Evfratov 30 nt (0.7942 versus 0.7565), and Ryu (0.6349 versus 0.6058)—and closely matched Evo 1 7B across all three. Both 7B Evo models retained an edge on *infA* (0.8486 and 0.8584) and DH10B (0.7083 and 0.7289), consistent with direct bacterial exposure during pretraining. On three-domain taxonomy classification across 1,500 fragments, CreatiPhage-1.6 reached 0.9960 macro AUROC, matching CreatiPhage-1.5 (0.9960) and sitting within 0.0013 of Evo 2 7B (0.9973; Fig. 2i).

### 2.3 Higher viral quality, protein foldability, and functional annotation in generated genomes

We sampled 1,024 sequences longer than 1 kb from CreatiPhage-1.6 under the same unconditional protocol used for CreatiPhage-1.5 and CreatiPhage-1, using random 4-nt primers, temperature 0.95, and a 96 kb stream cap (Section 3.4). Mean generated length matched CreatiPhage-1.5 at 55.9 kb, whereas geNomad-predicted gene count rose from 71.1 to 76.0 genes per sequence (77,849 geNomad-predicted genes in total; median 72 per record; mean length 672 bp; Table 2).

**Table 2:** Collection-level evaluation of 1,024 generated sequences per phage model. CreatiPhage collections share one sampling protocol; the megaDNA column analyzes archived samples from the official checkpoint. Bold marks the best value on viral quality, protein foldability, and functional annotation endpoints.

| Endpoint | CreatiPhage-1.6 | CreatiPhage-1.5 | CreatiPhage-1 | megaDNA |
|---|---|---|---|---|
| geNomad score, median over all inputs | **0.9206** | 0.9113 | 0.7983 | 0.7527 |
| *Caudoviricetes* (% of all generated inputs) | **79.1** | 75.3 | 44.4 | 21.2 |
| Mean sequence length (kb) | 55.9 | 55.9 | 47.1 | 33.0 |
| Mean predicted genes per input | 76.0 | 71.1 | 55.5 | 51.6 |
| Mean predicted gene length (bp) | 672 | 718 | 750 | 548 |
| Marker pLDDT, generated / random medians | **52.12** / 22.21 | 36.06 / 20.52 | 26.05 / 19.21 | 28.62 / 18.49 |
| Phold functional category (% of predicted proteins) | **10.81** | 7.18 | 1.70 | 0.68 |

Median geNomad virus score across all 1,024 inputs rose to 0.9206 (IQR 0.785–0.958), ahead of CreatiPhage-1.5 (0.9113), CreatiPhage-1 (0.7983), and megaDNA (0.7527; Fig. 2e). Taxonomically, geNomad assigned 810 of 1,024 CreatiPhage-1.6 sequences to *Caudoviricetes* (79.1%), compared with 75.3% for CreatiPhage-1.5, 44.4% for CreatiPhage-1, and 21.2% for megaDNA (Fig. 2f).

The sharpest improvements appeared in protein structure confidence and functional annotation. Across 600 sampled geNomad marker proteins folded with ESMFold, CreatiPhage-1.6 raised median pLDDT to 52.12— gaining 16.06 points over CreatiPhage-1.5 (36.06) and 26.07 points over CreatiPhage-1 (26.05), versus 22.21 for length-matched random peptides (Fig. 2g). More than half of the folded CreatiPhage-1.6 markers reached pLDDT *≥* 50 (328/600, 54.7%), doubling CreatiPhage-1.5 (26.5%) and far exceeding CreatiPhage-1 (8.5%), while 92 markers (15.3%) reached pLDDT*≥* 70.

Phold assigned a named functional category to 8,416 of the 77,849 geNomad-predicted CreatiPhage-1.6 proteins (10.81%, from 8,634 structural hits), up from 7.18% in CreatiPhage-1.5, 1.70% in CreatiPhage-1, and 0.68% in megaDNA (Fig. 2h); 972 of 1,024 sequences carried at least one functional call (median seven). Sequence-based Pharokka annotation (PHANOTATE/Prodigal-gv) matched 4,491 of 92,217 coding sequences (4.87%; 2,306 MMseqs2 and 2,185 HMMER hits; median 87 CDS/record) to PHROG families, up from 2.73% in CreatiPhage-1.5.

### 2.4 Whole-record identity and CheckV completeness

The 1,024 CreatiPhage-1.6 sequences totaled 57,236,550 bases and were all mutually distinct under reverse-complement equivalence. Whole-record screening confirmed zero exact matches against all 918,726 records in the CreatiPhage-1.6 training pool and all 99,429 records in the CreatiPhage-1 source collection.

CheckV v1.1.1 graded 109 CreatiPhage-1.6 sequences (10.64%) as High-quality and 316 (30.86%) as Medium-quality, lifting the combined Medium-or-higher share from 27.83% in CreatiPhage-1.5 to 41.50% while reducing undetermined records from 558 (54.49%) to 341 (33.30%; Table 3). Among the 683 sequences with numeric estimates, median completeness reached 59.39% (IQR 40.39–82.24%, versus 57.46% in CreatiPhage-1.5). Notably, 45 of the 109 High-quality records—including 28 naturally `EOS`-terminated contigs such as `generated_00990`—reached 100.0% estimated completeness under CheckV’s AAI/HMM estimators. The zero count in the CheckV *Complete* tier reflects its boundary rule: CheckV v1.1.1 assigns *Complete* only when a contig carries exact *≥* 21-bp direct or inverted terminal repeats anchored at both ends, or viral sequence flanked on both sides by host DNA. Under unconstrained sampling from random 4-nt primers at temperature 0.95, verbatim repetition of a *≥* 21-bp 5^*′*^ prefix across 40–60 kb right before `EOS` did not occur.

**Table 3:** CheckV completeness tiers across 1,024 generated CreatiPhage-1.6 sequences. Percentages use all 1,024 inputs; 683 records received numeric completeness estimates, compared with 466 for CreatiPhage-1.5. ^*†*^CheckV v1.1.1 reserves *Complete* for contigs bearing *≥* 21-bp terminal repeats (DTR/ITR) or host-flanked provirus boundaries; 100.0%-estimated contigs lacking terminal repeats are graded High-quality.

| CheckV tier | CreatiPhage-1.6 records | CreatiPhage-1.6 share (%) | CreatiPhage-1.5 share (%) |
|---|---|---|---|
| Complete<sup>†</sup> | 0 | 0.00 | 0.00 |
| High-quality | 109 | 10.64 | 6.35 |
| Medium-quality | 316 | 30.86 | 21.48 |
| Low-quality | 258 | 25.20 | 17.68 |
| Not-determined | 341 | 33.30 | 54.49 |

### 2.5 Whole-chromosome multi-module synteny, training-pool novelty, and four-class 3D structures

Scaling from CreatiPhage-1 and CreatiPhage-1.5 to CreatiPhage-1.6 markedly improved both local operon assembly and whole-chromosome functional organization across the 1,024 generated sequences (Fig. 3b). In tailed phages, the terminase large subunit, portal protein, and major head protein form a co-directional head-and-packaging operon in that transcription order [7]. Phold detected all three genes in 116 CreatiPhage-1.6 sequences, placed them on the same strand in 114, and recovered a compact canonical terminase–portal–major head module (*≤* 20 kb) in 103 sequences (median span 7.25 kb; 90th percentile 11.11 kb; range 3.95–16.10 kb). By comparison, CreatiPhage-1.5 yielded 80 detected triples, 76 same-strand triples, and 72 compact modules, and CreatiPhage-1 yielded one of each—a 43% gain over CreatiPhage-1.5 and a two-order-of-magnitude jump over CreatiPhage-1. Gains extended across other multi-gene assemblies: canonical co-directional tail clusters (*≤* 25 kb) appeared in 16 CreatiPhage-1.6 records (median span 8.52 kb, versus 15 in CreatiPhage-1.5 and 1 in CreatiPhage-1), five-stage head-to-tail virion morphogenesis operons (*≤* 45 kb) doubled from 7 in CreatiPhage-1.5 to 14 in CreatiPhage-1.6 (median span 18.22 kb; 0 in CreatiPhage-1), and compact co-directional holin–endolysin lysis cassettes (*≤* 5 kb) rose from 0 and 1 to 7 (median span 1.14 kb). At the whole-record level, sequences co-encoding all five core phage functional categories increased 3.7-fold from 10 in CreatiPhage-1.5 to 37 in CreatiPhage-1.6 (0 in CreatiPhage-1).

**Figure 3:**
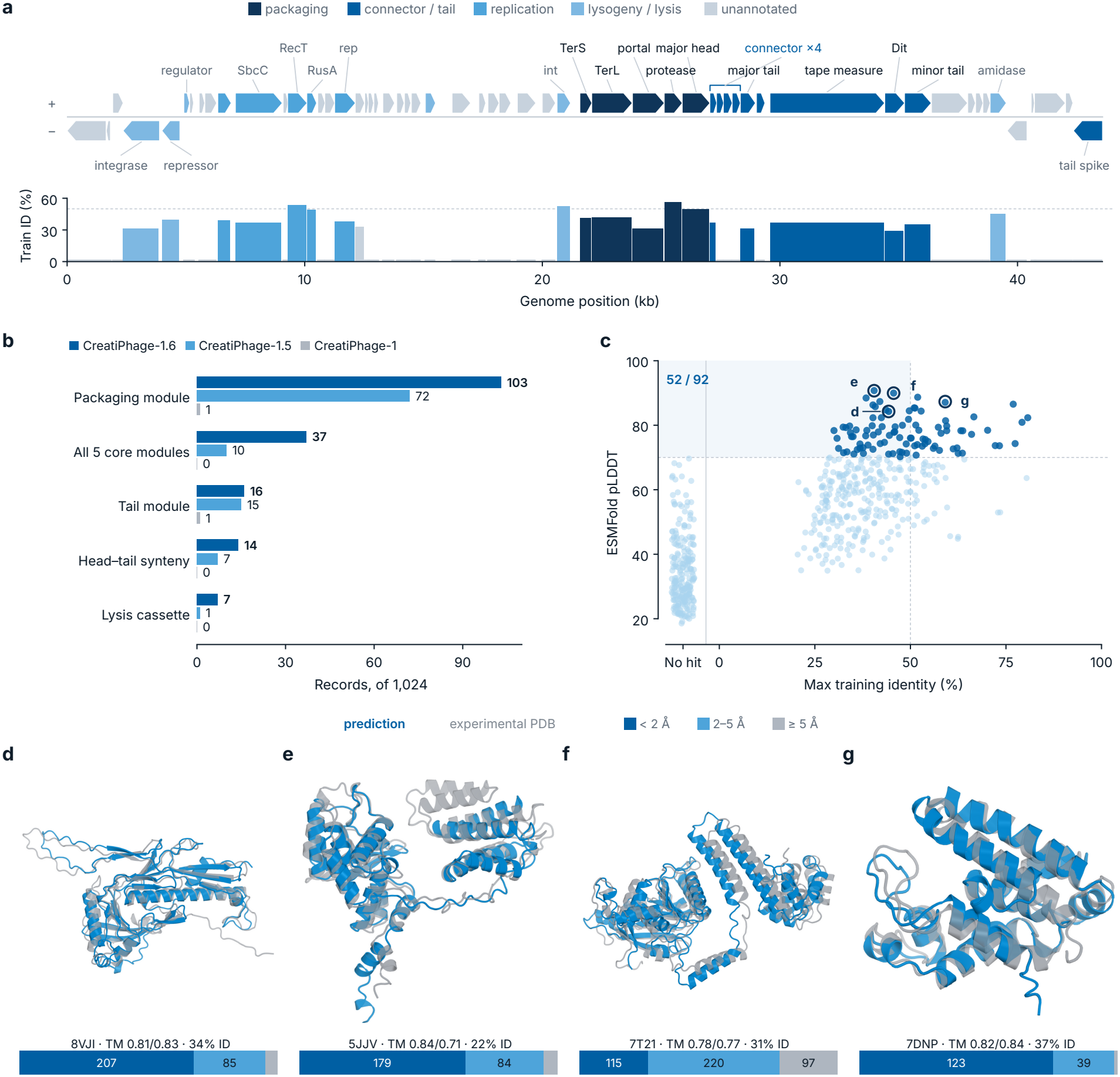
Whole-chromosome multi-module synteny, training-pool novelty, and four-class protein structures. **a**, Naturally EOS-terminated 43,573-bp chromosome `generated_00990` (CheckV High-quality, 100.0% AAI-estimated completeness, 0.0% contamination), showing predicted genes on forward (+) and reverse (*−*) strands (top) and each protein’s maximum amino-acid identity to the 46.87M-protein training pool at *≥* 50% query coverage (bottom; dashed line, 50%). **b**, Records (of 1,024 per model) encoding a compact canonical packaging module (*≤* 20 kb), all five core phage functional categories, a canonical tail module (*≤* 25 kb), a five-stage head-to-tail virion operon (*≤* 45 kb), or a co-directional holin–endolysin lysis cassette (*≤* 5 kb). **c**, ESMFold mean pLDDT versus maximum training-pool identity across all 600 scored CreatiPhage-1.6 markers plus capsid **d**; 228 markers without a *≥* 50%-coverage hit appear at left. The shaded quadrant (identity *<* 50%, pLDDT *≥* 70) contains 52 of the 92 high-confidence markers; circled points mark **d–g. d–g**, Rigid superpositions of ESMFold-predicted proteins (blue) onto experimental PDB structures (gray): **d**, major capsid `generated_00142_7` vs. phage Chi capsid (8VJI chain G); **e**, integrase `generated_00524_39` vs. XerH (5JJV chain A); **f**, helicase `generated_00958_31` vs. DnaB helicase (7T21 chain A); **g**, endolysin `generated_00724_123` vs. SagA (7DNP chain A). Bars show aligned C*α* pairs at *<* 2, 2–5, and *≥* 5 Å.

Figure 3a maps `generated_00990`, a naturally `EOS`-terminated 43,573-bp chromosome encoding 57 predicted genes that CheckV graded High-quality at 100.0% AAI-estimated completeness and 0.0% host contamination. Its layout mirrors temperate tailed phages end to end. Near the left end, a divergent lysogeny switch places reverse-strand integrase and transcriptional repressor genes (2.36–4.74 kb) opposite a forward-strand transcriptional regulator (4.92–5.15 kb), followed by a forward-strand recombination and replication cluster (6.34–12.13 kb). Downstream, an unbroken 14-gene forward-strand virion morphogenesis super-operon spans 21.58–36.37 kb (CDSs 34–47), linking terminase and head proteins to head–tail adaptors, tail structural components, a 4.82 kb tape measure protein, distal tail protein Dit, and minor tail protein, before a downstream amidase endolysin (38.85–39.52 kb) and a reverse-strand terminal tail spike gene (42.36–43.57 kb). Ten of the 56 adjacent gene junctions share translational overlaps, including three canonical 4-bp `ATGA` stop–start couplings. Sustaining co-directional operon order across 20–40 kb requires integrating sequence context five to ten times wider than the 4,096-token local window used in 12 of the 16 layers.

To test whether generated chromosomes and folded proteins were memorized from pretraining, we searched all 57 predicted proteins of `generated_00990` and all 600 ESMFold-evaluated CreatiPhage-1.6 markers against all 46.87M distinct proteins predicted from the 918,726 training records using MMseqs2 [8], excluding validation and test splits (Section 3.5). In `generated_00990`, 37 of 57 proteins had no training hit at *≥* 50% query coverage; the 20 matched proteins had a median maximum amino-acid identity of 38.9% to their closest training homolog and peaked at 56.5% across the entire chromosome (42.0% for its terminase large subunit, which folded at mean pLDDT 87.35; Fig. 3a). Across all 600 markers, 228 lacked a *≥* 50%-coverage training match, and the 372 matched markers showed a median maximum training identity of 38.7% (IQR 31.9–47.4%). Among the 92 high-confidence markers at pLDDT *≥* 70, 52 (56.5%) shared *<* 50% identity and 85 (92.4%) shared *<* 70% identity with any training protein (Fig. 3c).

Rigid superposition of ESMFold-predicted structures against experimental coordinates in the Protein Data Bank confirmed close structural agreement with known folds across four phage functional classes despite low sequence identity (Fig. 3d–g): (i) *Capsid*: Major head protein `generated_00142_7` (343 aa, mean pLDDT 84.27, 44.3% maximum training identity, encoded in a compact 6.57 kb forward-strand packaging module) aligned across 306 residues to the cryo-EM major capsid protein of bacteriophage Chi (PDB 8VJI chain G; 89.2% query and 92.2% reference coverage) [9], achieving query/reference TM-scores of 0.809 / 0.834 and RMSD 2.50 Å at 34.0% aligned sequence identity (207 of 306 C*α* pairs *<* 2 Å, 292 *<* 5 Å; Fig. 3d). (ii) *Recombinase*: Integrase `generated_00524_39` (293 aa, mean pLDDT 90.71, 40.5% maximum training identity) aligned across 278 residues to the crystal structure of tyrosine recombinase XerH (PDB 5JJV chain A; 94.9% query coverage) [10], yielding TM-scores of 0.845 / 0.711 and RMSD 2.52 Å at 21.6% aligned identity (179 pairs *<* 2 Å, 263 *<* 5 Å; Fig. 3e). (iii) *Replicative helicase*: DnaB-family helicase `generated_00958_31` (440 aa, mean pLDDT 89.95, 45.6% maximum training identity) aligned across 432 residues to cryo-EM replicative DNA helicase (PDB 7T21 chain A; 98.2% query and 96.4% reference coverage) [11], reaching TM-scores of 0.785 / 0.773 and two-domain RMSD 4.55 Å at 31.5% aligned identity (115 of 432 pairs *<* 2 Å, 335 *<* 5 Å) while recovering both the N-terminal collar and RecA-like ATPase domains (Fig. 3f). (iv) *Lytic enzyme*: Endolysin `generated_00724_123` (179 aa, mean pLDDT 87.33, 59.1% maximum training identity) aligned across 164 residues to peptidoglycan hydrolase SagA (PDB 7DNP chain A; 91.6% query coverage) [12], reaching TM-scores of 0.822 / 0.843 and RMSD 1.92 Å at 36.6% aligned identity (123 of 164 pairs *<* 2 Å, 162 *<* 5 Å; Fig. 3g).

### 2.6 Long-range chromosomal context and zero-shot operon-conditioned capsid completion

Because 12 of the 16 attention layers in CreatiPhage-1.6 restrict causal context to a 4,096-nucleotide sliding window and rely on four periodic global layers (layers 1, 5, 9, and 13) for chromosome-scale coupling, we profiled per-position next-token cross-entropy across the first 65,536 bases of 256 held-out CheckV-Complete test genomes (*≥* 65,536 bp; Section 3.6). CreatiPhage-1.6 outperformed CreatiPhage-1.5 and CreatiPhage-1 across the entire 65.5 kb horizon, lowering loss past the 4,096-token local window and sustaining low perplexity through 65.5 kb: mean perplexity dropped from 3.0329 in positions 1–4,096 to 2.8915 in 4,097–16,384, 2.8885 in 16,385–32,768, and 2.8943 in 32,769–65,536 (Fig. 4a; Table 4). The long-range cross-entropy reduction from 1–4 kb to 32–65.5 kb reached *−*0.0468 nats/token in CreatiPhage-1.6, 1.4-fold larger than in CreatiPhage-1.5 (*−*0.0331 nats/token) and 3.7-fold larger than in CreatiPhage-1 (*−*0.0126 nats/token).

**Table 4:** Long-range context perplexity and zero-shot operon-conditioned capsid completion on held-out test phages. Median values are reported with interquartile ranges (IQR) across the 28 held-out target phages (27 folded targets for CreatiPhage-1, as one target yielded no length-eligible complete ORF). Bold marks the best model on perplexity and structural fidelity endpoints.

| Endpoint | Targets | CreatiPhage-1.6 | CreatiPhage-1.5 | CreatiPhage-1 |
|---|---|---|---|---|
| Perplexity, positions 1–4,096 ↓ | 256 genomes | **3.0329** | 3.1812 | 3.4434 |
| Perplexity, positions 4,097–16,384 ↓ | 256 genomes | **2.8915** | 3.0709 | 3.3984 |
| Perplexity, positions 16,385–32,768 ↓ | 256 genomes | **2.8885** | 3.0743 | 3.3963 |
| Perplexity, positions 32,769–65,536 ↓ | 256 genomes | **2.8943** | 3.0776 | 3.4003 |
| Long-range ΔNLL (32–65.5 vs. 1–4 kb) ↓ | 256 genomes | −**0.0468** | −0.0331 | −0.0126 |
| Complete in-frame capsid ORFs (%) | 28 × 4 samples | **100.0** | **100.0** | 97.3 |
| Length-eligible ORFs, 200–500 aa (%) | 28 × 4 samples | **96.4** | **96.4** | 84.8 |
| ESMFold pLDDT, mean / median | 28 phages | **78.84 / 81.75** | 64.80 / 66.52 | 32.30 / 31.87 |
| WT TM-score, median (IQR) | 28 phages | **0.8304** (0.76–0.89) | 0.7516 (0.70–0.84) | 0.4337 (0.29–0.52) |
| Fold recovery, TM ≥ 0.75 (of 28) | 28 phages | **22** | 14 | 0 |
| WT sequence identity, median % (IQR) | 28 phages | 39.1 (24.8–49.1) | 28.6 (25.3–36.0) | 19.6 (18.6–21.5) |
| Training-pool hits (≥ 50% qcov) | Folded reps | 28 / 28 | 25 / 28 | 3 / 27 |
| Max training identity, matched median % (IQR) | Matched reps | 56.8 (46.1–62.8) | 43.8 (37.6–55.0) | 39.2 (34.7–40.6) |

**Figure 4:**
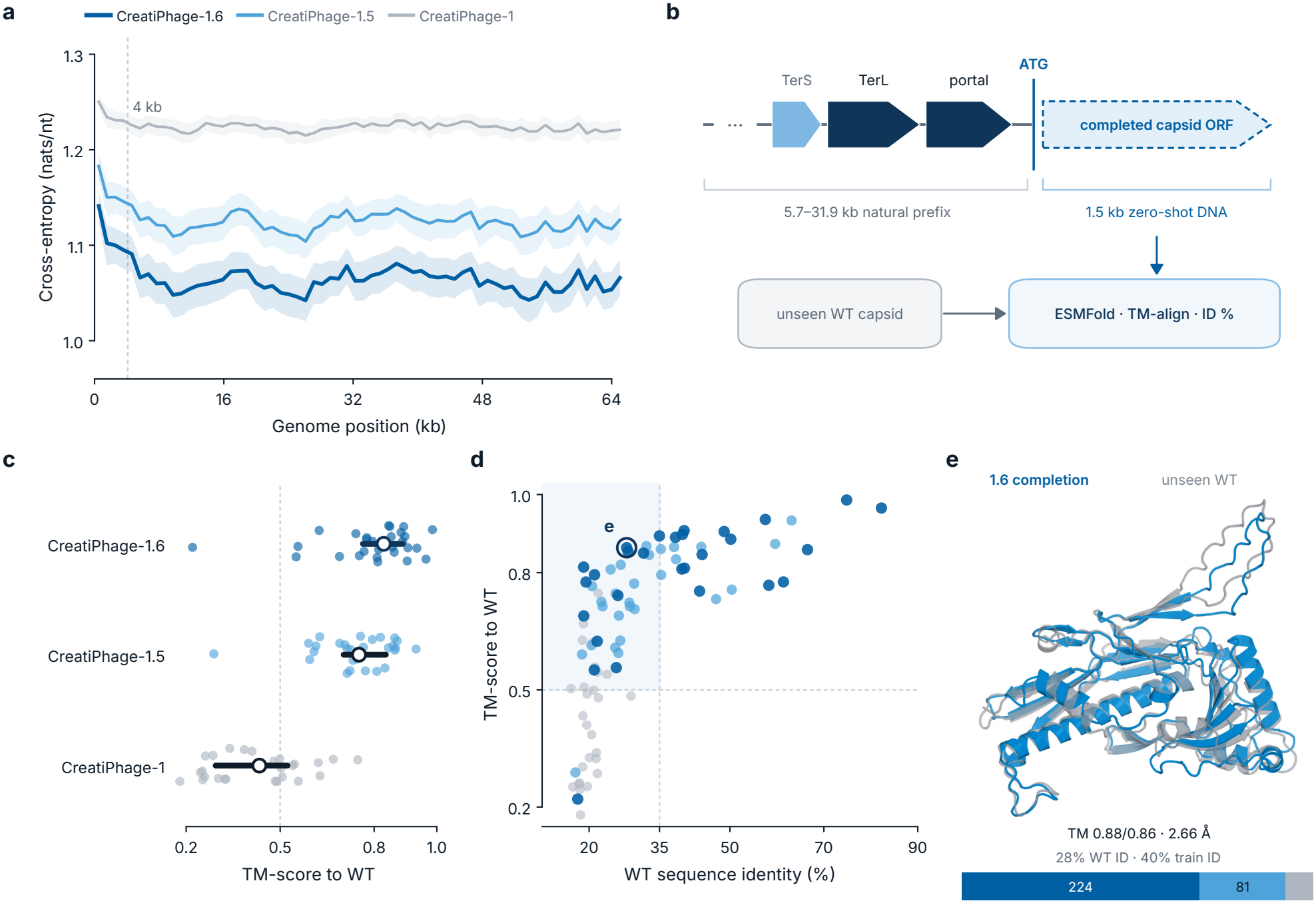
Long-range chromosomal context and zero-shot operon-conditioned capsid completion on held-out phages. **a**, Mean next-base cross-entropy in 1,024-bp bins across the first 65,536 bp of 256 held-out CheckV-Complete test genomes. Ribbons show 95% cross-genome bootstrap confidence intervals. The vertical dashed line marks the 4,096-bp local sliding-attention window. **b**, Zero-shot operon completion protocol. The natural upstream chromosome prefix spans 5.7–31.9 kb and is truncated right after the major-head `ATG` start codon behind `TerS, TerL,` and `portal.` Each model samples 1.5 kb of downstream DNA. The translated capsid ORF is folded with ESMFold and compared against the unseen wild-type (WT) capsid. **c**, Wild-type-normalized TM-scores across all 28 held-out phages. Points mark individual phages, thick bars span the interquartile range, open circles mark medians, and the vertical dashed line marks the TM = 0.50 fold boundary. **d**, Global amino-acid sequence identity to the unseen wild-type capsid versus wild-type-normalized TM-score. Dark blue, medium blue, and gray denote CreatiPhage-1.6, CreatiPhage-1.5, and CreatiPhage-1, respectively. The shaded region marks WT identity *<* 35% and TM *≥* 0.50, highlighting twilight-zone fold recovery. Circled point **e** marks `G6db6043a3ae.` **e**, Rigid superposition of the ESMFold-predicted CreatiPhage-1.6 completed capsid for held-out phage `G6db6043a3ae` onto the ESMFold-predicted unseen wild-type capsid. The generated capsid is blue and the wild-type capsid gray. The generated capsid was conditioned on a 27.6 kb prefix and has 340 aa, mean pLDDT 79.37, 28.0% WT identity, and 39.8% maximum training-pool identity. The wild-type capsid has 345 aa. Query/wild-type TM-scores are 0.876 / 0.864, with RMSD 2.66 Å. Aligned C*α* pair counts are 224 within *<* 2 Å, 81 within 2–5 Å, and 26 at *≥* 5 Å.

To test whether long-range context supports functional gene completion without fine-tuning, we evaluated zero-shot operon-conditioned capsid completion across 28 held-out test phages carrying forward-strand terminase–portal–major head clusters (Fig. 4b; Section 3.6). Prompted with each phage’s natural upstream sequence truncated right after the major-head `ATG` start codon (5,694–31,863 bp), each model sampled four 1,500-bp continuations at temperature 0.85, and the highest-likelihood complete 200–500 aa ORF was folded with ESMFold and aligned to the folded unseen wild-type capsid. CreatiPhage-1.6 produced complete in-frame ORFs in all 112 samples (100.0%), with 108/112 passing the 200–500 aa filter (108/112 for CreatiPhage-1.5; 95/112 for CreatiPhage-1). Selected CreatiPhage-1.6 capsids reached mean pLDDT 78.84 and median 81.75, approaching the 28 natural wild-type capsids (mean 84.55; Table 4), and achieved a median wild-type-normalized TM-score of 0.8304 (27/28 at TM *≥*0.50; 22/28 at TM *≥*0.75), well ahead of CreatiPhage-1.5 (0.7516; 14/28) and CreatiPhage-1 (0.4337; 0/28; Fig. 4c).

Auditing sequence identity against both the unseen wild-type capsids and all 46.87M training proteins confirmed that CreatiPhage-1.6 recovers native folds across broad divergence rather than copying homologs (Fig. 4d). Global identity to the unseen wild-type capsids spanned 17.6%–82.3% (median 39.1%, IQR 24.8%– 49.1%; TM-aligned median 35.1%). Within the *<* 35% wild-type identity twilight zone (shaded TM *≥* 0.50 quadrant in Fig. 4d), seven CreatiPhage-1.6 completions reached TM *≥* 0.75 (18.8%–35.0% global and 12.5%– 33.4% aligned identity). Whereas the held-out wild-type capsids had close training relatives (median maximum training identity 96.0%), CreatiPhage-1.6 completions diverged to a median of 56.8% (28/28 matched at *≥* 50% query coverage, versus 25/28 for CreatiPhage-1.5 and 3/27 for CreatiPhage-1; Table 4): nine fell below 50% training identity, six satisfied TM *≥* 0.75, *<* 40% wild-type, and *<* 50% training identity, and two fell below 30% wild-type and 40% training identity at TM *>* 0.85.

Figure 4e shows twilight-zone target `G6db6043a3ae`, prompted with a 27,629-bp prefix (6.7-fold longer than the 4,096-nt window). CreatiPhage-1.6 generated a 340-residue capsid (mean pLDDT 79.37, versus 345 aa and 88.27 for wild type) with only 28.0% global (25.4% aligned) wild-type identity and 39.8% maximum training identity, yet superposed onto the predicted wild-type fold at query/wild-type TM-scores of 0.876 / 0.864 (RMSD 2.66 Å, versus wild-type TM-scores of 0.747 and 0.503 for CreatiPhage-1.5 and CreatiPhage-1).

## 3 Methods

### 3.1 Corpus expansion and frozen evaluation splits

We retained the dereplicated viral corpus pipeline and frozen evaluation splits established for CreatiPhage-1.5 [4], assembled from GenBank, the Metagenomic Gut Virus catalogue, the Gut Phage Database, MetaVR, and PhageScope collections [13, 14, 15, 16, 17] after quality filtering and skani dereplication (*≥* 99% ANI over *≥* 95% coverage) [18]. To expand high-confidence training coverage for CreatiPhage-1.6, we applied CheckV quality grading to previously ungraded upstream viral records and promoted 131,410 additional Complete (68,252 records, 3.663 Gbp) and High-quality (63,158 records, 3.169 Gbp) representatives into the training core (Table 5). All promoted records were screened against the frozen CreatiPhage-1.5 validation and test components to preserve zero component overlap across splits. No bacterial host genomes were included in pretraining.

**Table 5:** Composition of the CreatiPhage-1.6 training and evaluation data pack. Base counts measure stored sequence once before two-pass orientation and window packing. Validation and test splits are identical to CreatiPhage-1.5.

| Partition | Records | Bases (Gbp) | Median length (kb) |
|---|---|---|---|
| Training, complete or high (core) | 546,311 | 26.784 | 42.8 |
| Training, medium (fill) | 372,415 | 13.111 | 30.3 |
| Validation | 3,000 | 0.145 | 40.5 |
| Test | 7,500 | 0.359 | 40.3 |

Each of the 546,311 core records appeared once on the forward strand and once as its reverse complement across two training passes. Remaining space in the 131,072-token packing windows was filled without repetition from all 372,415 medium-quality records (19.72% and 19.59% of tokens in passes 1 and 2), yielding 66.68 billion planned non-padding tokens across 522,744 packed windows (97.3% window occupancy, with residual tail positions padded). Fragmented core records and medium-tier fill segments were prefixed with `FRAGMENT` before `BOS`, with `FRAGMENT` masked from Engram *k*-mer lookups.

### 3.2 Architecture and pretraining recipe

CreatiPhage-1.6 is a 16-layer single-nucleotide Transformer with hidden dimension 1,024 and 299,060,608 parameters. Attention blocks use grouped-query attention with 16 query heads, 4 key/value heads, QK normalization, and rotary embeddings (*θ* = 10,000). Global causal attention is applied at layers 1, 5, 9, and 13, while all other layers use 4,096-token sliding-window causal attention. Layer 2 incorporates Engram sequence-indexed memory (262,144 slots, dimension 384) [19], using direct lookup for *k∈ {* 3, 6} and four hash heads for *k* = 12. Learned block attention residuals operate with block size 4 [20], and bias-free SwiGLU layers [21] use intermediate width 4,608 in layers 1–15 and 2,304 in layer 16. The tied seven-token primary readout supplies next-token cross-entropy, while a bias-free 64-way auxiliary head predicts the next three nucleotides jointly (loss weight 0.1) at every position followed by three standard bases.

Pretraining ran for 43,562 optimizer steps at a fixed global batch size of 12 windows of 131,072 tokens (1,572,864 window slots per step) using FP32 master weights, BF16 autocast, and gradient clipping at 2.0. Matrix parameters were optimized with Muon [22] (peak learning rate 0.02, minimum 6.67 *×* 10^*−*5^, *β* = 0.95) and remaining parameters with AdamW (peak learning rate 3*×* 10^*−*4^, minimum 10^*−*6^, *β* = (0.9, 0.95)), under a 2,000-step linear warmup and cosine decay. Following the CreatiPhage-1.5 stabilization schedule, peak weight decay was 0.05, with feed-forward weight decay held at zero for the first 4,000 steps and ramped linearly over the next 2,000 steps.

### 3.3 Predictive benchmarks and Evo baseline protocol

We evaluated CreatiPhage-1.6 (step 43,562) alongside CreatiPhage-1.5 (step 32,440), CreatiPhage-1 (step 23,274), official megaDNA weights, Evo 1 7B [5], and Evo 2 7B [6]. Perplexity was computed on the 3,000-record validation split (145,266,880 target tokens) and 7,500-record test split (359,029,874 target tokens) over contiguous chunks of up to 32,768 bases, pooling primary-head cross-entropy across all scored targets before exponentiation.

Frozen-representation benchmarks followed the CreatiPhage-1.5 and megaDNA task definitions [4, 1]. For CreatiPhage-1.6, frozen features concatenated mean-pooled hidden states from layers 4, 8, and 13 (3,072 dimensions), matching the relative depths used in CreatiPhage-1.5 and CreatiPhage-1 (layers 4, 8, and 13 of 13; 2,304 dimensions). Evo 1 7B and Evo 2 7B concatenated token-wise RMS-normalized (*ϵ* = 10^*−*6^) mean-pooled representations from blocks 10, 20, and 32 (12,288 dimensions) under identical five-fold cross-validation splits. The regression suite comprised *infA* mutational fitness (4,599 variants) [23], Evfratov 20-nt and 30-nt 5^*′*^-UTR libraries (11,692 and 11,889 variants) [24], Ryu native-condition translation efficiency (1,339 top-quartile gene windows from *Klebsiella oxytoca* M5al measured in *E. coli* MG1655; BioProject PRJNA578767) [25], and DH10B translation efficiency (1,050 top-quartile genes; GEO GSE152664) [26]. Ridge regression was scored by mean and standard deviation of Spearman correlation across five folds. Three-domain taxonomy classification trained a logistic probe on 500 fragments per domain (1,500 total) under stratified five-fold cross-validation and reported macro one-versus-rest AUROC.

### 3.4 Unconditional generation and collection-level annotation

Autoregressive sampling for CreatiPhage-1.6 matched the CreatiPhage-1.5 and CreatiPhage-1 protocol: we sampled from uniform-random 4-nt DNA primers at temperature 0.95 without top-*k* truncation, splitting `EOS`-delimited contigs from 96,000-token streams until collecting 1,024 sequences strictly longer than 1 kb.

Each generated input was scored once in geNomad [27] with unclassified records retained in the denominator. To estimate the *Caudoviricetes* baseline for the CreatiPhage-1.6 training core, we combined a 7,595-record subsample from the existing 10,000-record CreatiPhage-1.5 core geNomad audit with geNomad classifications of 2,405 randomly sampled newly promoted core records (exact proportional weighting of 414,901 versus 131,410 records), yielding 9,141 *Caudoviricetes* calls out of 10,000 (91.41%). Whole-record deduplication and training-set screening treated forward and reverse-complement strands as equivalent, comparing binary token sequences directly across all 918,726 CreatiPhage-1.6 training records and 99,429 CreatiPhage-1 records. CheckV v1.1.1 (database v1.5) [28] assigned completeness tiers across all 1,024 CreatiPhage-1.6 records. Pharokka v1.7.1 [29] (PHROG database v1.4.0 [30]) called coding sequences with PHANOTATE on 1,023 inputs and Prodigal-gv on one input, counting each MMseqs2 or HMMER family match once. Phold [31] performed structure-informed functional annotation across all geNomad-predicted proteins, and ESMFold [32] folded 600 generated geNomad marker proteins alongside 600 length-matched random peptides.

Multi-gene synteny audits used Phold functional calls on geNomad coordinates. Canonical head-and-packaging modules required co-directional calls for terminase large subunit, portal protein, and major head protein in transcription order within a 20 kb genomic span, excluding non-local pairings separated by 28–68 kb. Canonical tail modules required co-directional calls within 25 kb in the order major tail/tube/sheath *→*tail length tape measure*→* distal tail/baseplate/fiber/spike; five-stage head-to-tail virion morphogenesis operons required terminase large subunit *→*portal *→*major head*→* tape measure *→*distal tail/baseplate/fiber/spike on one strand within 45 kb; and holin–endolysin lysis cassettes required co-directional calls within 5 kb. Five-module whole-record co-occurrence required Phold calls for head and packaging, connector, tail, lysis, and DNA/RNA metabolism on the same record without a gene-order constraint. For capsid structural superposition, we folded canonical-module major head proteins with ESMFold, aligned the C*α* backbone of `generated_00142_7` (mean pLDDT 84.27) to bacteriophage Chi major capsid protein chain G (PDB 8VJI) [9] using TM-align [33], and rendered the reference-normalized superposition in PyMOL (rendered coordinate RMSD 2.51 Å; TM-align unweighted RMSD 2.50 Å across 306 aligned C*α* pairs).

### 3.5 Training-pool protein novelty and non-capsid structural alignment

To quantify amino-acid novelty relative to the viral training corpus, we queried all 57 predicted proteins of `generated_00990` (Fig. 3a), all 600 ESMFold-scored CreatiPhage-1.6 markers, and the illustrated capsid `generated_00142_7` (Fig. 3c) against all 46,873,955 distinct predicted proteins from the 918,726 training records (546,311 core and 372,415 fill; validation and test splits excluded) using MMseqs2 (`-s 5.7`, `--max-seqs 1000`) [8]. For each query, we recorded the highest amino-acid identity among hits covering at least 50% of the query length, leaving queries without qualifying hits unmatched. High-confidence non-capsid markers were folded in full atomic detail with ESMFold (four recycles) on an NVIDIA A100 GPU, screened against experimental chains in the Protein Data Bank, and superposed with `tmtools` v0.3.0 (TM-align) [33] onto PDB entries 5JJV chain A [10], 7T21 chain A [11], and 7DNP chain A [12] before ray-traced rendering in PyMOL under uniform camera and lighting settings.

### 3.6 Long-context profiling and zero-shot operon-conditioned capsid completion

For long-context profiling, we randomly sampled 256 CheckV-Complete genomes of length *≥* 65,536 bp (seed 42) from the frozen 7,500-genome test split. Single-pass causal forward evaluations were run over `BOS` plus the first 65,536 nucleotides in BF16 autocast with FP32 primary-head cross-entropy for CreatiPhage-1.6, CreatiPhage-1.5, and CreatiPhage-1, and 95% confidence intervals were estimated from 2,000 cross-genome bootstrap resamples.

For zero-shot operon-conditioned capsid completion, we selected 28 distinct test-split genomes carrying an ordered forward-strand terminase–portal–major head module with upstream prefix length 5,694–31,863 bp and wild-type major head length 262–431 aa. Prompted with the natural upstream sequence truncated immediately after the major-head `ATG` start codon, each model sampled four 1,500-bp continuations at temperature 0.85. For each target and model, the complete 200–500 aa in-frame ORF with the highest per-base model log-probability was folded with ESMFold and compared against the ESMFold-predicted unseen wild-type capsid by wild-type-normalized TM-score, global sequence identity, and TM-aligned identity. All folded wild-type and model-completed capsids were searched against the 46.87M-protein training database with MMseqs2 (`-s 5.7`, `--max-seqs 1000`, *≥* 50% query coverage) to record qualifying hit counts and matched maximum training identities.

## 4 Discussion

CreatiPhage-1.6 shows that jointly scaling a phage-specialized Transformer to 299.06M parameters and a 39.90 Gbp viral corpus advances likelihood modeling, representation transfer, and *de novo* generation. Using 4% of the parameters of Evo 1 7B and Evo 2 7B, CreatiPhage-1.6 beats Evo 1 7B on held-out phage perplexity (2.7939 versus 2.9628) and comes within 1.9% of Evo 2 7B (2.7412). Although pretrained without bacterial genomes, it exceeds Evo 2 7B on three of four bacterial translation-efficiency assays and closely matches Evo 1 7B, reflecting shared phage–host translational grammar, while the remaining gap on *infA* and DH10B aligns with direct bacterial exposure in both 7B corpora. Matched-step validation loss at step 21,000 dropped from 1.1394 nats/token in CreatiPhage-1.5 to 1.1182 nats/token in CreatiPhage-1.6, though isolating parameter scaling from core-corpus expansion awaits dedicated ablation.

The sharpest gains emerge in chromosome-scale organization, structural diversity, and zero-shot gene completion. Stabilized pretraining across 16 layers—keeping the layer-wise near-zero feed-forward momentum fraction *≤*2.12 *×*10^*−*7^—lifted median marker pLDDT from 36.06 to 52.12, Phold coverage from 7.18% to 10.81%, CheckV Medium-or-higher completeness from 27.83% to 41.50%, compact packaging operons (*≤*20 kb) from 72 to 103, and five-module co-occurrence from 10 to 37 per 1,024 sequences. Screening against all 46.87M training proteins showed that 52 of 92 high-confidence markers (pLDDT *≥* 70) share *<* 50% training identity, while PDB alignments confirmed accurate folds across generated capsids, recombinases, replicative helicases, and endolysins. In parallel, 65.5 kb loss profiling showed sustained low perplexity past the 4,096-nt local window, and prompting frozen CreatiPhage-1.6 with 5.7–31.9 kb operon prefixes enabled zero-shot capsid completion that recovered predicted wild-type folds at median TM-score 0.8304, including twilight-zone designs below 30% wild-type and 40% training identity. Because unconstrained sampling leaves termini without exact *≥* 21-bp repeats for CheckV *Complete*, coupling operon-conditioned design and explicit terminal closure with DNA synthesis and plaque validation is the direct next step.

## Data and code availability

Public sequence sources are cited in Section 3.1; figure source data and plotting scripts accompany the manuscript. Inference and export code is available on GitHub at https://github.com/dhnihaoya/CreatiPhage-1.6 (Apache-2.0), and pretrained CreatiPhage-1.6 weights are hosted on Hugging Face at https://huggingface.co/dinghhhhhhhhhhhhhhh/CreatiPhage-1.6-300M (CC BY 4.0).

## References

[1] Shao, B. and Yan, J. A long-context language model for deciphering and generating bacteriophage genomes. Nature Communications, 15:9392, 2024. doi: 10.1038/s41467-024-53759-4.

[2] CreatiPhage Biotechnology Co., Ltd. CreatiPhage-145M [pretrained model]. Hugging Face, 2026. URL https://huggingface.co/dinghhhhhhhhhhhhhhh/CreatiPhage-145M.

[3] Ding, H., Wu, N., and Qiu, T. CPDD: Adapting an autoregressive DNA language model for bidirectional phage genome modeling. bioRxiv, 2026. doi: 10.64898/2026.11.07.765118.

[4] Ding, H., Wu, N., and Qiu, T. CreatiPhage-1.5: An improved DNA language model for bacteriophages. bioRxiv, 2026. doi: 10.64898/2026.11.29.769972. URL https://huggingface.co/dinghhhhhhhhhhhhhhh/CreatiPhage-1.5.

[5] Nguyen, E., Poli, M., Durrant, M. G., Kang, B., Katrekar, D., Li, D. B., et al. Sequence modeling and design from molecular to genome scale with Evo. Science, 386(6723):eado9336, 2024. doi: 10.1126/science.ado9336.

[6] Brixi, G., Durrant, M. G., Ku, J., Poli, M., Brockman, G., Chang, D., et al. Genome modelling and design across all domains of life with Evo 2. Nature, 652:1349–1361, 2026. doi: 10.1038/s41586-026-10176-5.

[7] Becker, B., de la Fuente, N., Gassel, M., Günther, D., Tavares, P., Lurz, R., et al. Head morphogenesis genes of the Bacillus subtilis bacteriophage SPP1. Journal of Molecular Biology, 268:822–839, 1997. doi: 10.1006/jmbi.1997.0997.

[8] Steinegger, M. and Söding, J. MMseqs2 enables sensitive protein sequence searching for the analysis of massive data sets. Nature Biotechnology, 35:1026–1028, 2017. doi: 10.1038/nbt.3988.

[9] Sonani, R. R., Esteves, N. C., Scharf, B. E., and Egelman, E. H. Cryo-EM structure of flagellotropic bacteriophage Chi. Structure, 32:856–865.e3, 2024. doi: 10.1016/j.str.2024.03.011.

[10] Bebel, A., Karaca, E., Kumar, B., Stark, W. M., and Barabas, O. Structural snapshots of Xer recombination reveal activation by synaptic complex remodeling and DNA bending. eLife, 5:e19706, 2016. doi: 10.7554/eLife.19706.

[11] Oakley, A. J. and Xu, Z.-Q. Cryo-EM structure of Escherichia coli DnaB replicative DNA helicase (PDB entry 7T21). Worldwide Protein Data Bank, 2022. doi: 10.2210/pdb7T21/pdb.

[12] Hyun, Y., Baek, Y., Lee, C., Ki, N.-H., Ahn, J., Ryu, S., et al. Structure and function of the autolysin SagA in the type IV secretion system of Brucella abortus. Molecules and Cells, 44(7):517–528, 2021. doi: 10.14348/molcells.2021.0011.

[13] Benson, D. A., Cavanaugh, M., Clark, K., Karsch-Mizrachi, I., Lipman, D. J., Ostell, J., et al. GenBank. Nucleic Acids Research, 41:D36–D42, 2013. doi: 10.1093/nar/gks1195.

[14] Nayfach, S., Páez-Espino, D., Call, L., Low, S. J., Sberro, H., Ivanova, N. N., et al. Metagenomic compendium of 189,680 DNA viruses from the human gut microbiome. Nature Microbiology, 6:960–970, 2021. doi: 10.1038/s41564-021-00928-6.

[15] Camarillo-Guerrero, L. F., Almeida, A., Rangel-Pineros, G., Finn, R. D., and Lawley, T. D. Massive expansion of human gut bacteriophage diversity. Cell, 184(4):1098–1109.e9, 2021. doi: 10.1016/j.cell.2021.01.029.

[16] Fiamenghi, M. B., Camargo, A. P., Chasapi, I. N., Baltoumas, F. A., Roux, S., Egorov, A. A., et al. Meta-virus resource (MetaVR): expanding the frontiers of viral diversity with 24 million uncultivated virus genomes. Nucleic Acids Research, 54: D801–D812, 2026. doi: 10.1093/nar/gkaf1283.

[17] Wang, R. H., Yang, S., Liu, Z., Zhang, Y., Wang, X., Xu, Z., et al. PhageScope: a well-annotated bacteriophage database with automatic analyses and visualizations. Nucleic Acids Research, 52:D756–D761, 2024. doi: 10.1093/nar/gkad979.

[18] Shaw, J. and Yu, Y. W. Fast and robust metagenomic sequence comparison through sparse chaining with skani. Nature Methods, 20:1661–1665, 2023. doi: 10.1038/s41592-023-02018-3.

[19] Cheng, X., Tian, R., Zeng, W., Dai, D., Chen, Q., Wang, B., et al. Conditional memory via scalable lookup: a new axis of sparsity for large language models. 2601.07372, 2026. doi: 10.48550/arXiv.2601.07372. URL https://github.com/deepseek-ai/Engram.

[20] Kimi Team, Chen, G., Zhang, Y., Su, J., Xu, W., Pan, S., et al. Attention residuals. 2603.15031, 2026. doi: 10.48550/arXiv.2603.15031. URL https://github.com/MoonshotAI/Attention-Residuals.

[21] Shazeer, N. GLU variants improve Transformer. 2002.05202, 2020. doi: 10.48550/arXiv.2002.05202.

[22] Jordan, K. Muon: An optimizer for hidden layers in neural networks. Blog post, 2024. URL https://kellerjordan.github.io/posts/muon/.

[23] Kelsic, E. D., Chung, H., Cohen, N., Park, J., Wang, H. H., and Kishony, R. RNA structural determinants of optimal codons revealed by MAGE-Seq. Cell Systems, 3(6):563–571.e6, 2016. doi: 10.1016/j.cels.2016.11.004.

[24] Evfratov, S. A., Osterman, I. A., Komarova, E. S., Pogorelskaya, A. M., Rubtsova, M. P., Zatsepin, T. S., et al. Application of sorting and next generation sequencing to study 5′-UTR influence on translation efficiency in Escherichia coli. Nucleic Acids Research, 45:3487–3502, 2017. doi: 10.1093/nar/gkw1141.

[25] Ryu, M.-H., Zhang, J., Toth, T., Khokhani, D., Geddes, B. A., Mus, F., et al. Control of nitrogen fixation in bacteria that associate with cereals. Nature Microbiology, 5:314–330, 2020. doi: 10.1038/s41564-019-0631-2.

[26] Espah Borujeni, A., Zhang, J., Doosthosseini, H., Nielsen, A. A. K., and Voigt, C. A. Genetic circuit characterization by inferring RNA polymerase movement and ribosome usage. Nature Communications, 11:5001, 2020. doi: 10.1038/s41467-020-18630-2.

[27] Camargo, A. P., Roux, S., Schulz, F., Babinski, M., Xu, Y., Hu, B., et al. Identification of mobile genetic elements with geNomad. Nature Biotechnology, 42(8):1303–1312, 2024. doi: 10.1038/s41587-023-01953-y.

[28] Nayfach, S., Camargo, A. P., Schulz, F., Eloe-Fadrosh, E., Roux, S., and Kyrpides, N. C. CheckV assesses the quality and completeness of metagenome-assembled viral genomes. Nature Biotechnology, 39:578–585, 2021. doi: 10.1038/s41587-020-00774-7.

[29] Bouras, G., Nepal, R., Houtak, G., Psaltis, A. J., Wormald, P.-J., and Vreugde, S. Pharokka: a fast scalable bacteriophage annotation tool. Bioinformatics, 39:btac776, 2023. doi: 10.1093/bioinformatics/btac776.

[30] Terzian, P., Olo Ndela, E., Galiez, C., Lossouarn, J., Pérez Bucio, R. E., Mom, R., et al. PHROG: families of prokaryotic virus proteins clustered using remote homology. NAR Genomics and Bioinformatics, 3:lqab067, 2021. doi: 10.1093/nargab/lqab067.

[31] Bouras, G., Grigson, S. R., Mirdita, M., Heinzinger, M., Papudeshi, B., Mallawaarachchi, V., et al. Protein structure-informed bacteriophage genome annotation with Phold. Nucleic Acids Research, 54:gkaf1448, 2026. doi: 10.1093/nar/gkaf1448.

[32] Lin, Z., Akin, H., Rao, R., Hie, B., Zhu, Z., Lu, W., et al. Evolutionary-scale prediction of atomic-level protein structure with a language model. Science, 379(6637):1123–1130, 2023. doi: 10.1126/science.ade2574.

[33] Zhang, Y. and Skolnick, J. TM-align: a protein structure alignment algorithm based on the TM-score. Nucleic Acids Research, 33:2302–2309, 2005. doi: 10.1093/nar/gki524.

